# Oligodendrocyte-Specific Overexpression of *Rfwd2* Causes Cognitive Deficits in Mice by Interacting with CNPase

**DOI:** 10.64898/2026.12.11.773373

**Authors:** Ella Q. Yu, Ryan Feher, Ryan Ma, Zhao-Wen Wang, Xin-Ming Ma

## Abstract

Oligodendrocytes, the cells responsible for generating and maintaining the myelin sheath surrounding neuronal axons, are essential for normal brain function. Oligodendrocyte dysfunction has been implicated in psychiatric and neurodevelopmental disorders associated with working memory deficits. However, the mechanisms by which oligodendrocyte dysfunction contributes to these cognitive deficits remain poorly understood. RFWD2, also known as COP1, is an E3 ubiquitin ligase that regulates protein stability by targeting specific substrates for ubiquitination and degradation. Dysregulation of E3 ubiquitin ligases has increasingly been linked to neurodevelopmental and psychiatric disorders. Notably, some individuals with autism carry three copies of the *RFWD2* gene. Consistently, our previous studies showed that Rfwd2 conditional overexpression mice, which express three copies of Rfwd2 throughout the brain, exhibit autism-like behaviors accompanied by reduced dendritic spine density and impaired synaptic function in medial prefrontal cortex (mPFC) pyramidal neurons. However, the role of RFWD2 in oligodendrocytes remains unknown. To model the increased Rfwd2 gene dosage observed in some individuals with autism, we generated *Rfwd2* conditional overexpression (***Rfwd2*^cOE^**) mice that overexpress RFWD2 specifically in oligodendrocytes. These mice were produced by crossing Rfwd2-loxP mice with Oligo2-Cre mice. We found that RFWD2 is expressed in oligodendrocytes within the mouse brain and that its protein levels are elevated in these oligodendrocytes in *Rfwd2* cOE mice. Behaviorally, *Rfwd2*^cOE^ mice exhibited deficits in spatial working memory as assessed by the Y-maze test compared with littermate controls. In addition, these mice displayed increased anxiety-like behavior in the elevated zero maze tests. Mechanistically, RFWD2 physically interacts with CNPase, a myelin-associated enzyme, and CNPase protein levels were decreased in oligodendrocytes of *Rfwd2*^cOE^ mice, suggesting CNPase as a potential substrate for RFWD2. RFWD2 also downregulates MBP levels in oligodendrocytes of *Rfwd2*^cOE^ mice. Together, these findings identify a previously unrecognized role for oligodendrocyte RFWD2 in cognitive and emotional behaviors. Given the well-established relationship between dendritic spine structure, synaptic function, and cognition, these results suggest that oligodendrocyte RFWD2 may influence neuronal connectivity, synaptic function and cognitive function.

## Introduction

Protein homeostasis is tightly regulated by the ubiquitin-proteasome system (**UPS**), in which the E3 ubiquitin ligase E3 plays a key role in the selective degradation of protein substrates^1,2^. Dysregulation of these enzymes is closely linked to disease^3,4^. Among them, Ring Finger and WD Domain 2^5^ (**RFWD2**, also known as COP1) is an E3 ubiquitin ligase^5^ that localizes to both the nucleus and cytoplasm^6,7^. It acts as a critical negative regulator of its various substrates, including the transcription factors Etv4 and Etv5, and FOXO1^8–20^. Because FOXO1 regulates synaptogenesis^18,21,22^ and Etv4 and Etv5 are essential for dendritic spine development and cognitive function^23^, RFWD2 may significantly remodel dendritic spines and impact synaptic function and cognitive performance. In vivo mouse studies show that *Rfwd2* deletion in neural stem cells causes brain abnormalities in heterozygous mice and perinatal death in homozygous mice^24^; RFWD2 also plays a key role in tau-mediated neurodegeneration^25^. In humans, genome-wide association studies have linked RFWD2 to autism^26^ and schizophrenia^27,28^, both of which feature working memory deficit as a core cognitive deficit^29–31^. Furthermore, copy number variations implicate RFWD2 in autism spectrum disorder (ASD), with ASD patients carrying three copies of *RFWD2* gene^26^. Consistent with this, our previous study found that heterozygous *Rfwd2* knockin mice, which overexpress three copies of *Rfwd2* in neurons under a synapsin 1 promoter, exhibit autistic-like behaviors^32^. While the role of RFWD2 in the brain is cell-type specific, its function in oligodendrocytes remains unknown.

Oligodendrocytes are specialized glial cells responsible for myelination in the central nervous system (**CNS**)^33^. Myelin plays a key role in neural plasticity underlying learning and memory^34,35^. Oligodendrocyte precursor cells (**OPCs)** account for more than half of all glial cells in the human brain^36^. OPCs make up roughly 5%–8% of cells in the adult CNS and about 10% of total brain cells^37,38^. Together, oligodendrocyte-lineage cells in the adult brain play a core role in neuroplasticity, learning, and memory, but the underlying mechanisms are not known^39,40^. Notably, oligodendrocytes are essential for working memory^41^. Therefore, we hypothesize that RFWD2 has distinct functions across different cell types. Specifically, RFWD2 in oligodendrocytes plays a key role in mPFC-dependent working memory, likely by regulating its substrates to influence neuronal function through remodeling dendritic spines.

Our proteomics analysis showed that CNPase (2′,3′-cyclic nucleotide 3′-phosphodiesterase, also known as CNP, an enzyme of the 2H phosphodiesterase family^42^) is a potential substrate of RFWD2. CNPase is one of the most abundant proteins in myelin, constituting roughly 4% of total myelin protein and serving as a classic molecular marker for mature oligodendrocytes^43^. Its expression is minimal or absent in early oligodendrocyte precursor cells (OPCs) and becomes highly upregulated during maturation into myelinating oligodendrocytes^43–45^. Within mature oligodendrocytes, CNPase is localized to the soma and noncompact myelin^46^. Although *Cnpase* null mice produce and maintain compact myelin that appears structurally normal^47^, CNPase is essential for the integrity of axons and neural circuits^47^.

Specifically, it is required to form a normal oligodendrocyte inner tongue process around small-diameter axons, and *Cnpase1*-null mice exhibit axonal dysfunction and degeneration very early in postnatal life (postnatal day 7)^48^. Furthermore, compact myelin formed by transplanted *Cnpase* null oligodendrocytes induces similar degenerative changes in shiverer axons which are normally dysmyelinated but structurally intact^48^. Ultimately, CNPase deficiency induces ultrastructural defects in the axon/myelin-unit ^47,48^, disrupts axon-glia interactions, and compromises paranodal integrity at nodes of Ranvier in the CNS, consequently driving progressive axonal degeneration ^49^.

Beyond structural support, CNPase plays a critical role in oligodendrocyte-mediated axonal protection from injury^45^ and is among the most commonly downregulated oligodendrocyte genes in neuropsychiatric disorders ^50,51^. Maintaining proper CNPase levels is essential for normal brain function. For example, *Cnpase* heterozygous knockout mice show anxiety-like behaviors, depression-like behavior, impaired social interaction, impaired initiation of executive functions, and catatonia (a severe neuropsychiatric syndrome that disrupts movement, speech, and behavior), all of which are accompanied by microgliosis, astrogliosis, and axonal degeneration upon aging^52,53^.

In addition, a homozygous missense mutation in the human *CNPase* gene correlates with white matter loss and neurodegeneration^54^, while *CNPase* gene mutations in dogs are linked to lysosomal storage disease accompanied by myelin abnormalities ^55,56^.

These findings highlight the vital importance of CNPase in the brain. However, regulation of CNPase expression in the mouse brain remains unclear.

In the present study, we aimed to determine the role of RFWD2 in mouse oligodendrocytes using oligodendrocyte-specific *Rfwd2* conditional overexpression *(**Rfwd2*****^cOE^**) mice generated with Olig2 Cre driven by the Olig2 promoter. Our results showed that cOE mice exhibited spatial working memory deficits and anxiety-like behaviors. Furthermore, we identified that CNPase is a potential substrate of RFWD2 in oligodendrocytes, found that CNPase interacts with RFWD2, and observed that CNPase protein levels were decreased in oligodendrocytes of cOE mice.

## Method

### Generation of Rfwd2 conditional overexpression (knockin) (*Rfwd2*^cOE^) mice

All Animal experimental procedures were approved by the Animal Care and Use Committee of UConn Health. The study was conducted in accordance with the ethical principles of animal use and care. Rfwd2 conditional overexpression-floxed mice (*Rfwd2^cOE-^*^flox/flox^) were generated using the CRISPR/Cas9 technique, as reported in our previous study^32^. *Rfwd2*^flox/+^ mice were crossed with C57BL/6J mice for 10 generations. Olig2-Cre mice (#025567, Jackson Lab) were bred into homozygous Rfwd2 knockin flox (*Rfwd2^ckOE-^*^flox/flox^) mice to generate heterozygous (*Rfwd2*^+/flox^; Olig2^+/Cre^) mice. These mice were then used to generate homozygous ***Rfwd2***^cOE^ (*Rfwd2^cOE-^*^flox/flox^; Olig2^+/Cre^), heterozygous (*Rfwd2^cOE-^*^flox/+^; Olig2^+/Cre^), and wild-type (**Wt**) (*Rfwd2^+/+^; olig2^+/Cre^*, *Rfwd2^cOE-flox/flox^; olig2^+/+^*) mice. In *Rfwd2*^cOE^ mice, Rfwd2 is specifically overexpressed in Olig2-Cre-expressing oligodendrocytes in the mouse brain. Male *Rfwd2*^cOE^ heterozygous mice showed a significant increase in RFWD2 levels in oligodendrocytes (**Fig. 2**) compared to WT controls. These *Rfwd2*^cOE^ mice are viable, fertile, of normal size, and show normal locomotor activity in the open field test. Only heterozygous mice and WT littermates were used in the experiments unless otherwise specified. *Rfwd2*^cOE+/−^ or cOE refers to heterozygous mice.

### Behavioral tests

All behavioral tests were conducted using 3-month-old mice on a C57BL/6J background. Mice were briefly handled daily for one week prior to testing. On the day of testing, mice were allowed to habituate to the testing room for 1 h before the start of the experiment. Animal activity was recorded using the ANY-maze video tracking system.

Between trials, any debris was removed, and the apparatus was cleaned with 70% ethanol. All behavioral assessments were performed by an experimenter blinded to the treatment conditions.

### Open field test (OPT)

The OFT was performed as described previously^32,57^. Briefly, the box was a 50cm × 50cm × 35cm container. A single mouse was placed in the center of the open field, and its activity was recorded for 5 min with the ANY-maze video tracking system. Between tests, the box was wiped with 70% alcohol. Total distance traveled and the time spent in the central area of the open field were analyzed by an experimenter blinded to treatment conditions.

### Y-maze test

Spatial working memory was analyzed using the Y-maze test, as previously described ^58^. The Y-maze consists of three symmetrical arms separated by 120° (San Diego Instruments). Each mouse was placed at the maze center and allowed to freely explore for 5 min. The order and number of arm entries were recorded using the ANY-maze video tracking system. Alternations were defined as consecutive entries into three different arms (e.g., ABC, BCA), and percent alternations were calculated as: % alternation = [(number of alternations)/(total number of arm entries - 2)] × 100.

### Elevated Zero Maze Test

Anxiety-like behavior was assessed using the elevated zero maze as described in our previous reports^59,60^. The zero maze (San Diego Instruments) was made of white plastic with two closed quadrants (bordered by 6-inch walls on both sides) and two open quadrants (bordered by 0.25-inch curbs). At the start of testing, a mouse was placed in the center of a closed quadrant facing the closed area. and recorded for 5 min with the ANY-maze video tracking system. The time spent in the open quadrants (arms) was analyzed and used to evaluate anxiety-like behavior.

### Three-chamber social test

The test was performed as described in our previous reports^32^. The box was divided into three chambers (center and two side chambers) by two separating walls with 4 cm × 7 cm cut-out doors, which allowed access to each chamber. The two side chambers contained small, empty wire cages with slits to allow direct nose-to-nose or nose-to-tail social contact between mice. The test consisted of three sessions: habituation, sociability and social novelty preference. The first session began with a 10-minute habituation period, during which the test mouse was allowed to explore all three chambers. This was followed by a sociability test, in which a sex- and weight-matched novel mouse was placed in one of the small wire cages in one of the side chambers (mouse 1, M1), while the other small cage served as a non-social stimulus. The final session was the social novelty test, in which another unfamiliar mouse was placed in the small cage in the other side chamber. Video recordings were captured using the Any Maze. The time spent interacting with each mouse or empty cage (nose ≤ 2 cm) was scored using the Any Maze system.

### Co-immunoprecipitation (Co-IP)

The entry clone carrying the human gene *CNPase* (HsCD00041530), was obtained from DNASU. The *CNPas* gene was cloned into pDEST-3Flag-ccdB by Gateway technology. HEK293FT cells were cultured in DMEM medium supplemented with 10% fetal bovine serum. Co-transfection of pDEST-3Flag-CNPase with or without pCMV-MYC-RFWD2 was carried out using Polyjet (Signagen) as per the manufacturer’s instructions. After 48 hours, cells were washed with PBS once, lysed in immunoprecipitation (IP) buffer (1% Triton X-100, 0.5% NP40, 150 mM NaCl, 20 mM HEPES, pH=7.4, 1 mM EGTA, 1 x Complete mini protease inhibitor cocktail (Pierce)) by rotation at 4C for 1 hour. Cell lysates were centrifuged at 15,000 rpm for 15 mins.

Supernatants were incubated with protein-G Dyna beads (Bio-Rad) pre-coated with anti-MYC antibodies, followed by rotation overnight at 4°C. The Dyna beads were pelleted and stringently washed five times with IP buffer supplemented with 500 mM NaCl. The immunoprecipitated proteins were resolved on SDS/PAGE and subjected to immunoblotting.

### Western blot

Western blot was performed as described ^60^. Primary antibodies MYC and Flag were used.

### Immunohistochemistry

Mice were perfused transcardially with 4% formaldehyde (in 0.1 M sodium phosphate buffer, pH 7.4) under deep anesthesia with isoflurane. After fixation, brains were placed in 4% paraformaldehyde for 4 hours before being placed in 30% sucrose. Coronal sections (13 µm) were cut and mounted on gelatin-coated slides. Sections were blocked in PBS containing 1% BSA/10% normal goat serum/0.25% Triton X-100, pH 7.4, for 1 h at room temperature. Sections were stained subsequently with monoclonal CNPase antibody at 4°C overnight. Sections were stained simultaneously with monoclonal RFWD2 and polyclonal Olig2 antibodies. Primary antibodies were visualized with Cy3-labeled goat anti-rabbit IgG (The Jackson Laboratory, Bar Harbor, ME) and Alexa-Flur 488-labeled goat anti-mouse IgG (The Jackson Laboratory) and then counterstained with To-Pro3. Images were taken under identical conditions with a Zeiss LSM800 confocal microscope.

### Nissl staining and cell number analysis

Nissl staining was performed using crystal violet on coronal 13 µm sections as described in our previous studies, for checking brain morphology and assessment of cell number. Sections were then dehydrated through graded alcohol solutions, placed in xylene and sealed with DPX mountant on slides. Brain images were collected under a light Zeiss microscope (Zeiss). Exposure time was held constant during acquisition of all images. Neurons were counted using NIH ImageJ, and the results are presented as the number of neurons per mm^2^ as described^32^.

### Statistical analysis

All images were randomly taken under the same conditions using a Zeiss LSM800 confocal microscope and analyzed using NIH ImageJ as described ^61^. Data are shown as mean ± SEM. Statistical analyses were performed with unpaired T-test, or one-way ANOVA or two-way ANOVA followed by Tukey’s test ^62^. At least 6 images were analyzed for each mouse. *P* < 0.05 was defined as a significant difference.

## Results

### Generation of *Rfwd2*^cOE^ mice

To establish a transgenic mouse line of conditional, oligodendrocyte-specific overexpression of *Rfwd2*, a mouse line that contains an extra *Rfwd2* gene under the control of a flox-stop-flox cassette (*Rfwd2*^flox/flox^ mice) was generated as described in our previous study^32^. Heterozygous *Rfwd2* knockin mutant mice (*Rfwd2*^+/−^) expressing 3 copies of *Rfwd2* gene were then generated by crossing *Rfwd2*^flox/flox^ and olig2-cre mice (**Fig. 1A**). For *Rfwd2*^flox/flox^ mice, the PCR products from WT, Heterozygous *Rfwd2*^+/loxp^, and Homozygous *Rfwd2*^loxp/loxp^ mice were 469bp, 469bp plus 268bp, and 268bp, respectively (**Fig. 1B**). For Olig2-cre mice, the PCR products of WT, heterozygous and homozygous and homozygous were 323bp, 323bp plus 400bp, and 400bp, respectively. (**Fig. 1C**). *Rfwd2*^cOE+/−^ mice with higher levels of RFWD2 expression in oligodendrocytes, together with WT littermate controls, were used for the behavioral tests and other studies, unless specified otherwise.

**Figure 1.**
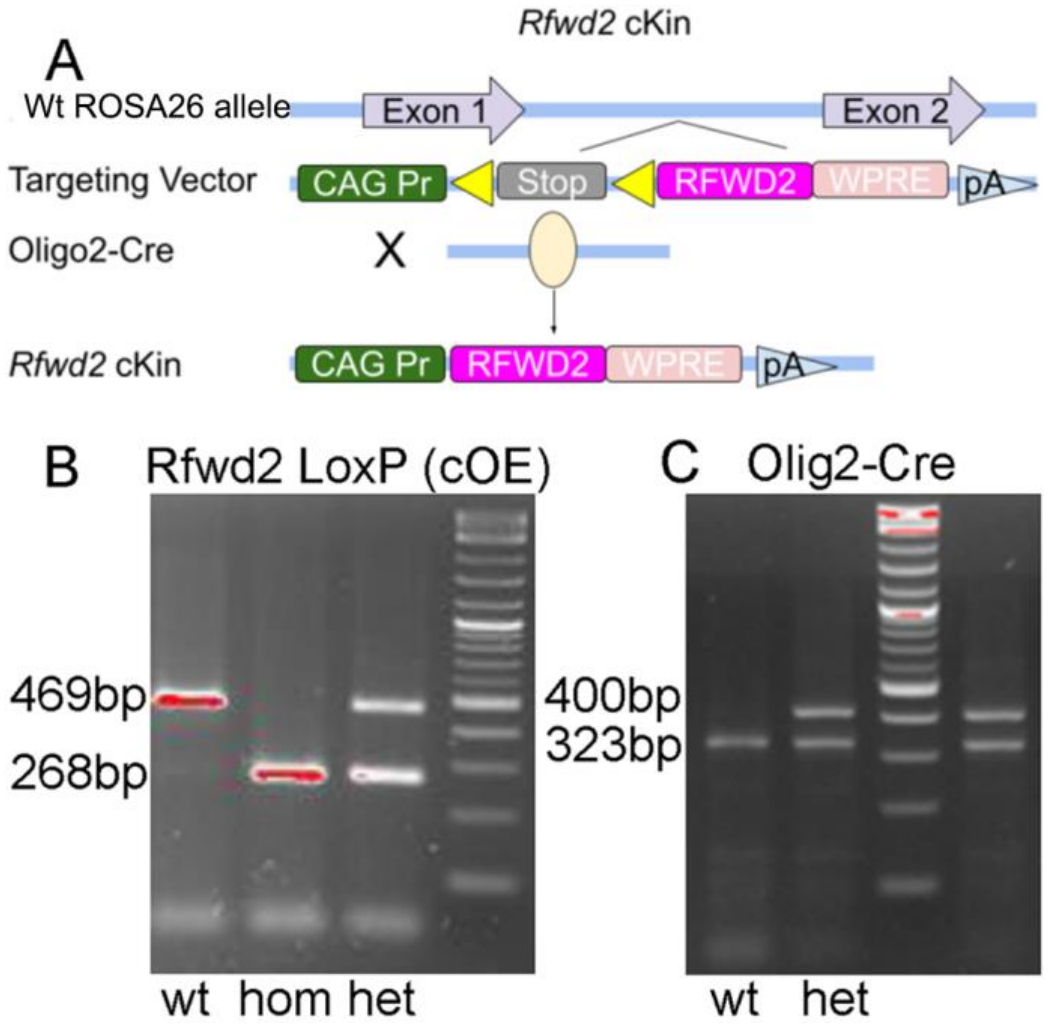
Generation of Rfwd2 conditional overexpression (*Rfwd2*^cOE^) mice. **A**. Schematic representation of the gene targeting strategy. Homozygous (**hom**) *Rfwd2* overexpression (knockin)-floxed (*Rfwd2*^flox/flox^) mice, in which Rfwd2 is controlled by the flox-stop-flox cassette, were generated by introducing the targeting vector CAG-Pr-loxp-Stop-loxp-Rfwd2-WPRE-pA sequences into the wild-type (Wt) ROSA26 allele of the C57/B6N mouse. The Cre recombinase protein driven by the olig2 promoter mediates the deletion of the stop cassette flanked by two loxp sites (yellow triangles). Heterozygous (**het**) *Rfwd2* overexpression mutant (Rfwd2 ^cOE+/−^) mice expressing Cre and 3 copies of *Rfwd2*, which were generated by crossing *Rfwd2*^flox/flox^ mice with olig2-Cre mice, were intercrossed to generate *Rfwd*2^+/−^, hom Rfwd2^+/+^ mice and Wt littermates. **B.** Genotyping of *Rfwd2*^+/−^ mice by PCR. **C**. Genotyping of olig2-cre mice by PCR.

**Figure 2.**
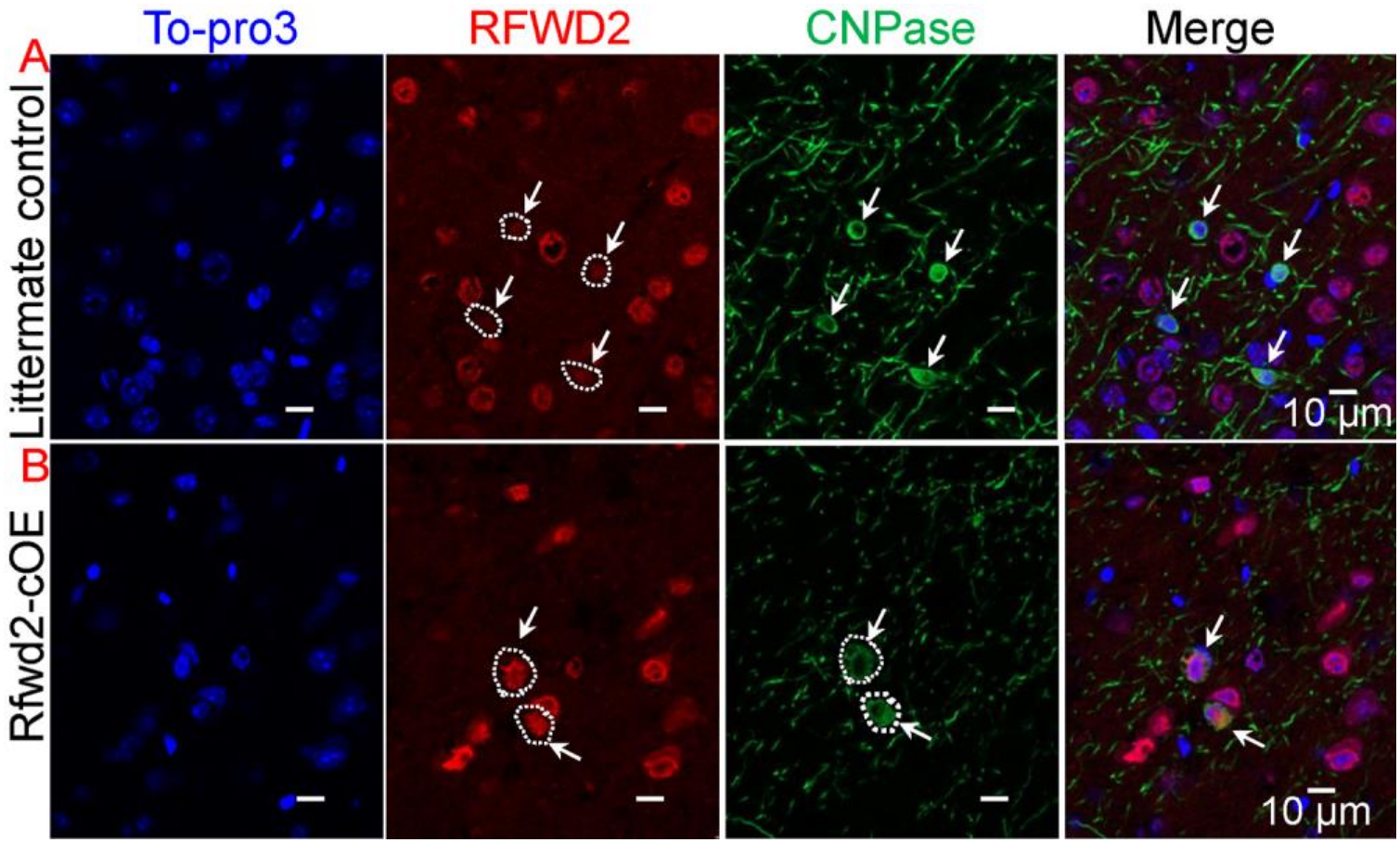
RFWD2 localizes to oligodendrocytes in the mouse brain and its fluorescence intensity increases in the oligodendrocytes of *Rfwd2*^cOE+/-^ mice. (**A)** RFWD2 protein is present in the nuclei and soma of CNPase-positive oligodendrocytes in the cortex of fixed forebrain sections from a littermate control mouse (white arrows in **A**). The fluorescence intensity in these CNPase-positive oligodendrocytes is lower than in neighboring cells (**A**) RFWD2 staining intensity is increased in CNPase-positive oligodendrocytes in the cortex (white arrows) of a *Rfwd2*^cOE+/-^ mouse expressing Olig2-Cre (**B**), compared to a littermate control mouse (**A**). The fluorescence intensity in these CNPase-positive oligodendrocytes of *Rfwd2*^cOE+/-^ mouse is comparable to that in neighboring cells. Fluorescence intensity in CNPase-positive oligodendrocytes: WT 49.8±3.1; het 76±5.8, P<0.01, arbitrary unit, t-test, 106 cells. Image J).

### RFWD2 is expressed in oligodendrocytes of the mouse forebrain cortex

Rfwd2^cOE+/−^ male mice and their littermate controls were fixed by perfusion, after which immunostaining was performed using a rabbit anti-RFWD2 antibody and a mouse anti-CNPase antibody (**Fig. 2**) or anti-Olig2 antibody as previously described in our studies^57,61^. Primary antibodies were visualized with appropriate secondary antibodies^57,61^. RFWD2 (dished circles and white arrows in **2A**) is found in oligodendrocytes of the forebrain cortex. Endogenous RFWD2 is also expressed in other neighboring cells.

As expected, RFWD2 fluorescence intensity increased in the CNPase-positive oligodendrocytes of Rfwd2^cOE+/−^ male mice compared with littermate controls (**Fig. 2B**). Similarly, RFWD2 fluorescence intensity increased in the Olig2-positive oligodendrocytes of Rfwd2^cOE+/−^ male mice relative to littermate controls (not shown). These results demonstrate the successful generation of Rfwd2^cOE+/−^ mice.

### There is no difference in gross morphology of the brain and cell number between Rfwd2^cOE+/−^ mice and littermate controls

*Rfwd2*^cOE+/−^ mice showed no differences in mPFC thickness or in cell number in the hippocampal DG, CA1 and CA3 regions compared to littermate controls (**not shown**). There were also no significant differences in body weight gain between WT and *Rfwd2*^cOE+/−^ mice during postnatal development (**not shown**).

These results demonstrate that *Rfwd2*^cOE+/−^ male mice have normal gross morphology in the hippocampus and mPFC.

### Male *Rfwd2*^cOE+/−^ mice show deficits in spatial working memory and anxiety-like behavior

*Rfwd2*^cOE+/−^ male mice showed normal locomotion and time spent in the center of the open field in the open field test compared to their male littermate controls (**Fig. 3A-B**). Interestingly, these *Rfwd2*^cOE+/−^ male mice exhibited a spatial working memory deficit in the Y-maze, marked by decreased spontaneous alternations and no change in total arm entries (**Fig. 3C-D**), and anxiety-like behaviors characterized by decreased time spent in the open arms of the elevated zero maze (**Fig. 3E**) compared to their littermate controls.

**Figure 3.**
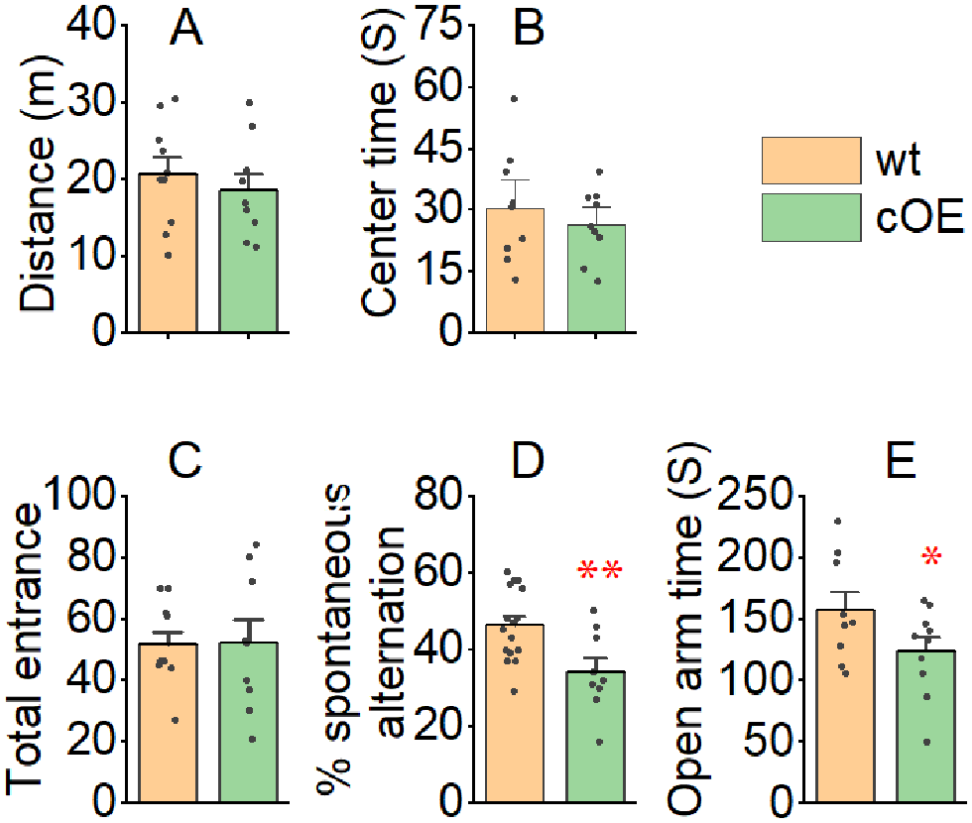
*Rfwd2*^cOE+/−^male mice showed spatial working memory deficits and anxiety-like behaviors. Compared to their wild-type (**Wt)** male littermates, *Rfwd2*^cOE+/−^ male mice (**cOE**) showed normal activity in the open field test (**A-B**), but deficits in spatial working memory in the Y-maze (**C-D**), anxiety-like behavior in the elevated zero maze (**E**) (n = 9-11). Data are shown as means ± SE. T-test. *P<0.01.

**Figure 4.**
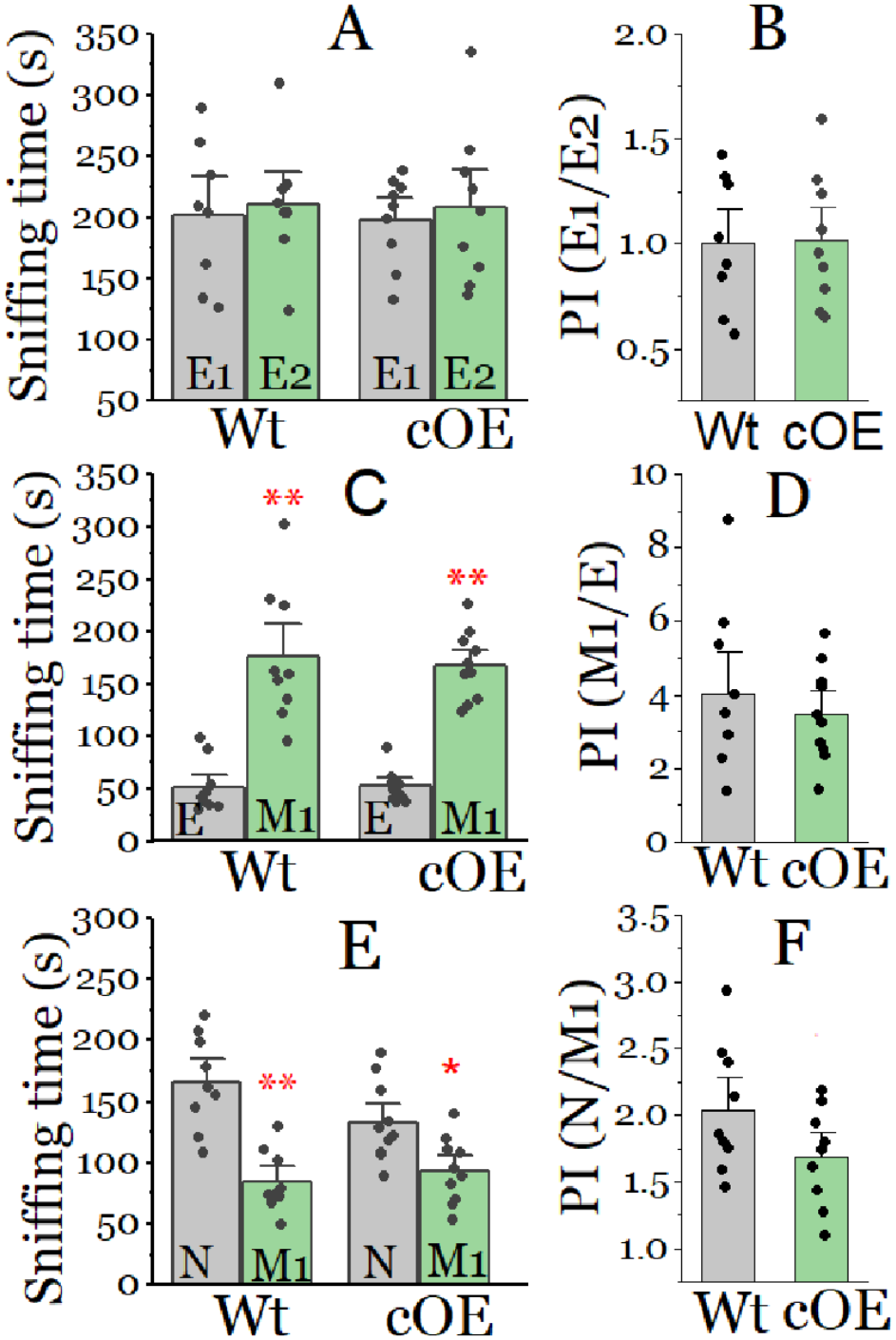
*Rfwd2*^cOE+/−^ male mice showed normal social interacting behaviors. **A-B**, habituation phase: wild-type (Wt) and cOE mice spent equal time in two empty chambers E1 and E2, **PI**, preference index. **C-D**, sociability phase: there was no difference in preference (M1/E ratio) for the novel mouse (M1) over the empty chamber (E) between cOE mice and Wt littermate controls. **E-F**, social novelty test: cOE mice spent less time sniffing the novel mouse (N) relative to the familiar mouse (M1) compared with littermate controls (Wt) (P < 0.05 cOE-N vs Wt-N, **E**), showing a trend toward decreased preference for the novel mouse N (N/M1 ratio, P=0.07) (**F**). A, C, E, Two-way ANOVA with Tukey’s test. B, D, F, T-test. n= 9-11, *P<0.05, **P<0.01.

These mPFC-dependent spatial working memory deficits may result from oligodendrocyte RFWD2-mediated alterations in axon terminals and synaptic function on neurons of the mPFC.

### Male *Rfwd2*^cOE+/−^ mice exhibit normal sociability, with a mild reduction in social novelty preference

The three-chamber test was performed on 3-month-old mice to assess social interaction behavior as described in our previous study^32^. During the habituation phase, *Rfwd2*^cOE+/−^ mice and their littermate controls showed a similar preference for the two empty chambers (**4A-B**). During the sociability session, both *Rfwd2*^cOE+/−^ and littermate control mice spent significantly more time with the novel mouse 1 (M1) than with the empty chamber E (p < 0.01, **4C**). However, *Rfwd2*^+/−^ mice did not show a significant difference in the preference index (**PI**) for novel mouse M1 compared with littermate controls (p > 0.05, **5D**). During the social novelty session (**4E-F**), a novel mouse N was introduced into the empty chamber E while the familiar mouse (M1) which was a novel mouse in the sociability session remained in place. Both Wt littermate controls and *Rfwd2*^c**OE+/-**^ mice spent more time interacting with the novel mouse N than with the familiar mouse M1. However, *Rfwd2*^c**OE+/-**^ mice spent significantly less time interacting with the novel mouse (N) relative to the familiar mouse (M1) than did WT littermate controls (p < 0.05, **4E**). *Rfwd2*^c**OE+/-**^ mice also showed a trend toward a decreased preference for the novel mouse compared with littermate controls, though this difference did not reach statistical significance (p = 0.07, **4F)**. Taken together, these results indicate that male *Rfwd2*^c**OE+/-**^ mice exhibit normal sociability, with a mild reduction in social novelty preference.

### CNPase interacts with RFWD2

Our previous proteomics study identified CNPase as a potential substrate of RFWD2 in the mouse medial prefrontal cortex (mPFC). To determine whether CNPase directly interacts with RFWD2, HEK293FT cells were either co-transfected with a pCMV vector encoding Myc-RFWD2 and pDEST vector encoding Flag-CNPase, or transfected with the Flag-CNPase vector alone as a negative control. Cells were harvested 48 hours post-transfection, and total protein lysates were extracted. Co-immunoprecipitation (co-IP) was performed using an anti-Myc antibody, and the immunoprecipitated complexes were analyzed by immunoblotting with anti-Flag and anti-Myc antibodies (**Fig. 5**). Flag-CNPase was detected in the Myc-RFWD2 immunoprecipitates, demonstrating that RFWD2 binds to CNPase.

**Figure 5.**
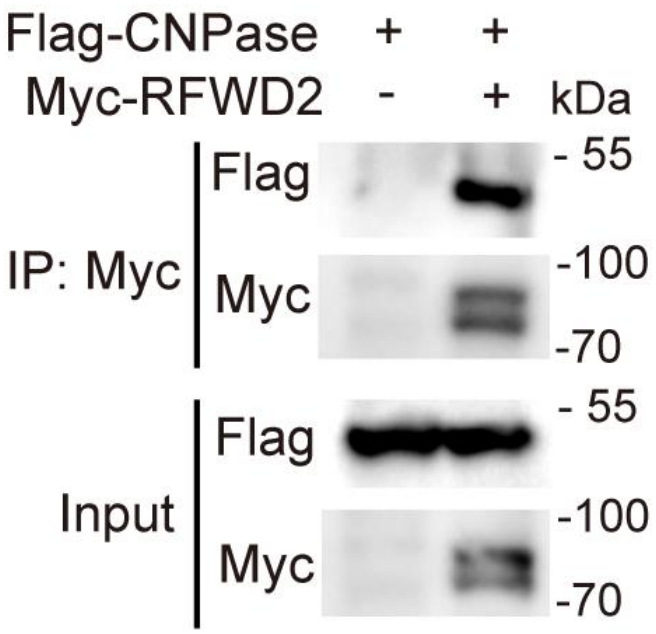
RFWD2 binds to CNPase. HEK293FT cells were either co-transfected with Myc-RFWD2 and Flag-CNPase or transfected with Flag-CNPase only, for 48 hours. Flag-CNPase that was pulled down by the Myc antibody was subjected to immunoblotting using antibodies specific to Flag or Myc.

### CNPase is a substrate of RFWD2

To determine whether RFWD2 overexpression promotes the degradation of CNPase in *Rfwd2* cOE mice, *Rfwd2* cOE mice and their littermate controls were transcardially perfused and fixed. Coronal brain sections containing the mPFC were immunostained with a rabbit anti-CNPase antibody, visualized using an Alexa Fluor 488-conjugated anti-rabbit IgG secondary antibody, and counterstained with TO-PRO-3. Because CNPase is heavily concentrated in the non-compact regions of the myelin sheath ^63,64^, its immunostaining can closely resemble axonal labeling. Specifically, as oligodendrocyte processes wrap tightly around axons and terminate at the paranodal junctions flanking the nodes of Ranvier, confocal fluorescence microscopy of CNPase often creates the visual illusion of outlining axonal tracts or terminal-like structures.

CNPase fluorescence intensity was significantly decreased in *Rfwd2* cOE mice compared to littermate controls (**Fig. 6**). These results suggest that RFWD2 downregulates CNPase protein levels *in vivo*, suggesting that CNPase is a potential substrate of RFWD2.

**Fig. 6.**
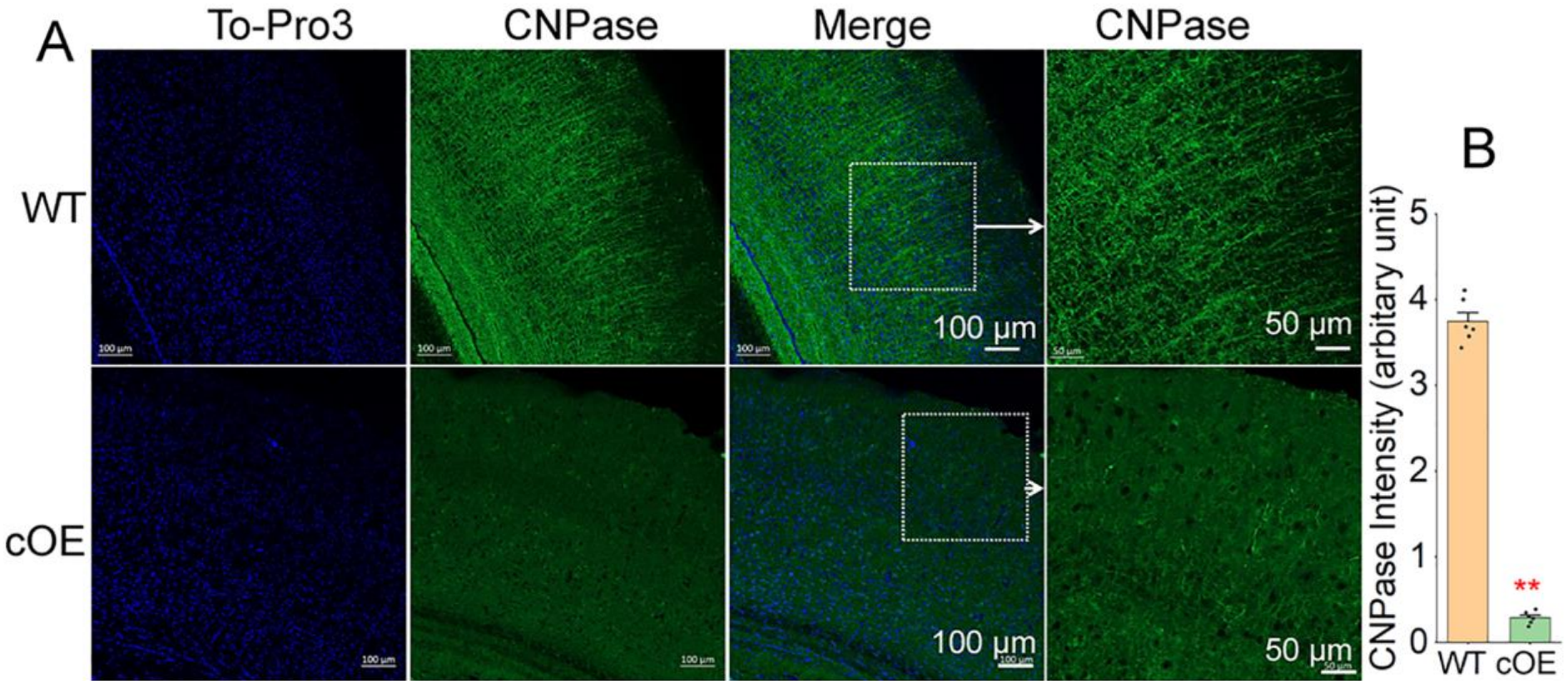
CNPase staining intensity decreased in the cortex of 3-month-old Rfwd2^cOE^ mice (bottom) compared to WT littermates (**A**). Fixed mouse sections were immuno-stained with a rabbit antibody specific to CNPase, visualized with an anti-rabbit IgG-Alexa Fluor 488, and then counterstained with To-Pro3. The fluorescence intensity of CNPase staining decreased in cOE mice compared to WT littermate controls (**B**). The fluorescence intensity was quantified using NIH ImageJ. P < 0.01. T-test.

### Myelin Basic Protein (MBP) is decreased in mPFC of Rfwd2^cOE^ mice

MBP is one of the most abundant proteins in the CNS, making up about 30% of total CNS myelin protein. It is produced by oligodendrocytes to compact myelin membranes and ensure rapid nerve signal transmission^65^. Fluorescence intensity of MBP staining was significantly decreased in the mPFC of *Rfwd2*^cOE^ mice compared to littermate controls (**Fig. 7**). These results suggest that RFWD2 downregulates MBP protein levels *in vivo*, supporting RFWD2 function in myelination. Taken together, RFWD2 may act as an E3 ligase for CNPase to regulate its levels and, in turn, orchestrate MBP function as well in oligodendrocytes.

**Fig. 7.**
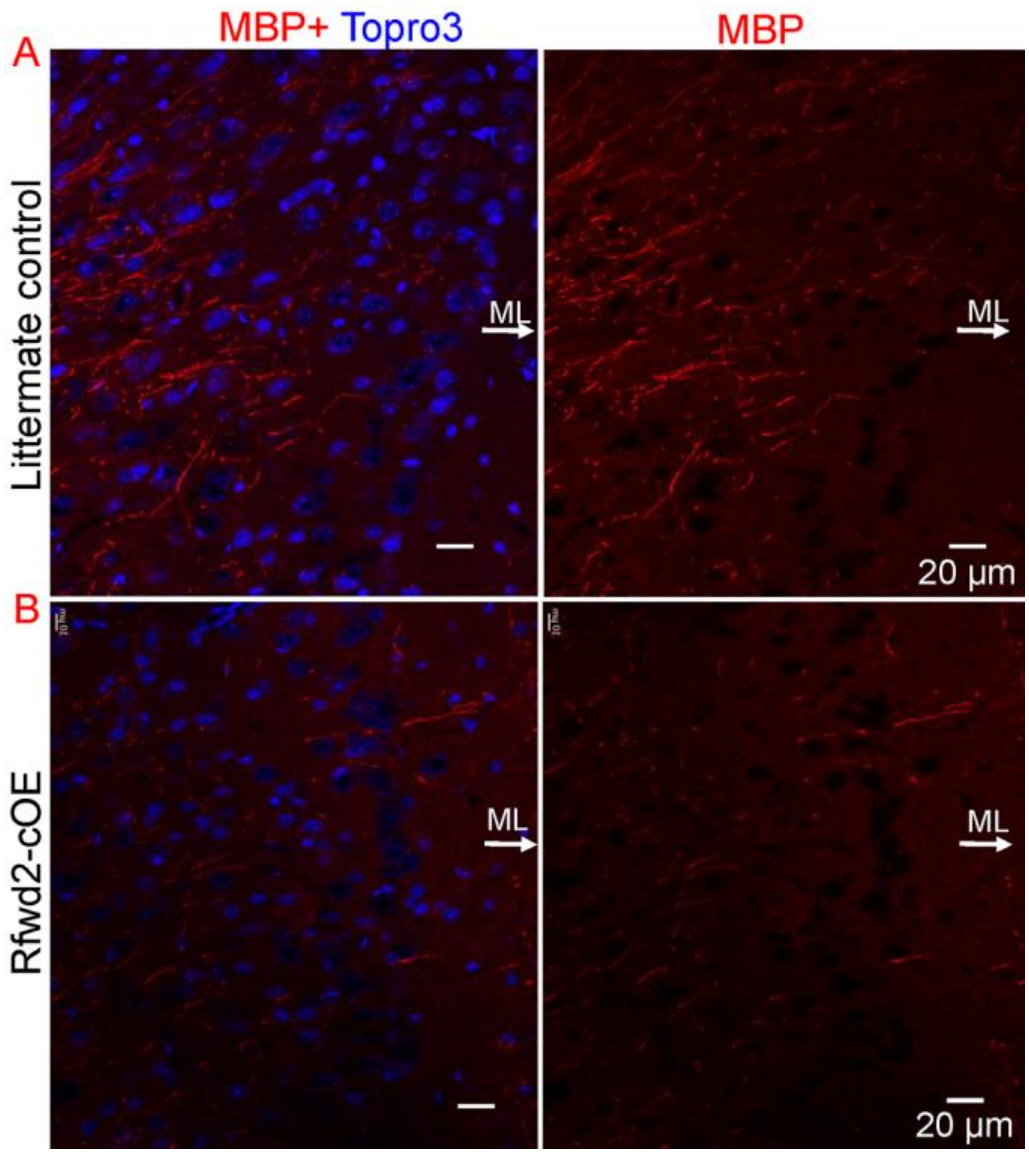
Representative confocal images show decreased fluorescence intensity of MBP staining in the mPFC of adult Rfwd2^cOE^ mice (**B**) compared to Wt littermate controls (**A**). Fixed mouse sections were immuno-stained with a rabbit antibody specific to MBP, visualized with an anti-rabbit IgG-CY3, and then counterstained with To-Pro3. The fluorescence intensity of MBP staining decreased in cOE mice compared to Wt littermate control. ML, midline. The fluorescence intensity was quantified using NIH ImageJ. P < 0.01. T-test.

## Discussion

### Oligodendrocyte-specific *Rfwd2*^cOE+/−^ mice showed cognitive deficits and anxiety-like behaviors

Copy number variations in the *Rfwd2* gene are associated with autism ASD, as evidenced by the presence of three *Rfwd2* copies in certain ASD patients^26^. In a previous study, we generated a neuron-specific *Rfwd2*^cOE+/−^ mouse containing an extra copy of *Rfwd2* to mimic the three-copy human ASD condition^32^. This model was characterized by elevated RFWD2 protein levels across pan-neuronal populations in mouse brain, alongside classic autistic-like and anxiety-like behaviors and spatial memory deficits in male mice compared to Wt littermate controls^32^. However, RFWD2 exhibits cell-type-specific functions as its role in oligodendrocytes has remained unknown. Oligodendrocytes play a central role in ASD by regulating myelin formation, neural signal speed, and brain connectivity ^66–70^. In the present study, we studied whether three copies of *Rfwd2* in oligodendrocytes can mimic ASD, since ASD patients carry 3 copies of the *RFWD2* gene^26^. We successfully generated oligodendrocyte-specific *Rfwd2*^cOE+/−^ mice carrying 3 copies of *Rfwd2* gene, in which RFWD2 protein levels were higher in oligodendrocytes compared to littermate controls. *Rfwd2*^cOE+/−^ mice displayed normal body weight and gross brain morphology during postnatal development compared to WT littermate controls. Behaviorally, these mice exhibited deficits in spatial working memory and increased anxiety-like behaviors. However, they showed no significant impairments in novel mouse interactions or sociability, displaying only a mild reduction in social novelty preference. Additionally, unlike neuron-specific *Rfwd2*^cOE+/−^ mice^32^, these oligodendrocyte-specific mutants did not display repetitive behaviors as assessed by self-grooming ^71^. Overall, while pan-neuronal overexpression of *Rfwd2* induces typical autism-like phenotypes, oligodendrocyte-specific *Rfwd2*^cOE+/−^ mice did not exhibit classic autism-like behaviors despite carrying three copies of *Rfwd2* in oligodendrocytes

The deficits in spatial working memory observed in oligodendrocyte-specific *Rfwd2*^cOE+/−^ mice align with spatial memory impairments previously reported in neuron-specific *Rfwd2*^cOE+/−^ male mice^32^. These findings are also consistent with spatial memory deficits seen in other mouse models of ASD and memory impairments documented in some patients with ASD^72^.

Furthermore, oligodendrocyte-specific male *Rfwd2*^cOE+/−^ mice exhibited heightened anxiety-like behaviors, mirroring the phenotypes of neuron-specific male *Rfwd2*^cOE+/−^ mice^32^. Consistent with previous reports on anxiety-like phenotypes, these mice spent less time in the open arms of the elevated zero maze ^72,73^. Similar anxiety-like behaviors have also been observed in other models of oligodendrocyte dysfunction ^74^, such as those driven by the deletion of Olig2^75^ or Chd8^76^. Taken together, these findings show oligodendrocyte dysfunction linked to anxiety phenotypes.

### CNPase is a potential substrate of RFWD2

CNPase is a classic molecular marker of mature oligodendrocytes^43^. Our previous proteomics data indicated that RFWD2 ubiquitinates mouse CNPase suggesting that CNPase is a potential RFWD2 substrate. Consistent with this, co-IP experiments confirmed a physical interaction between RFWD2 and CNPase (**Fig. 5**). Furthermore, CNPase levels in oligodendrocytes of the forebrain cortex of *Rfwd2* cOE+/- mice were lower than those in littermate controls (**Fig. 6**), which suggests that CNPase is degraded by RFWD2 via increased ubiquitination. Taken together, these results establish CNPase as a potential RFWD2 substrate. Further investigation into the exact ubiquitination sites of CNPase by RFWD2 is warranted.

Oligodendrocytes rely heavily on CNPase to metabolize extracellular 2′,3′-cAMP into 2′-AMP and subsequently into neuroprotective adenosine. Reduced CNPase impairs this conversion, disrupting local purinergic signaling that normally modulates presynaptic neurotransmitter release and protects synapses during stress or injury^45^. Additionally, CNPase is essential for maintaining the cytoplasmic channels within myelin sheaths that deliver metabolic support to axons. Without sufficient CNPase, axons develop spheroids and transport deficits that impair action potential propagation and spike-timing-dependent plasticity^47,77^. Ultimately, this disrupts axonal integrity and paranodal ion channel organization, leading to desynchronized neural signaling, aberrant synaptic remodeling, and progressive cognitive and working memory deficits and motor decline^47,49^ (**Fig. 8**). Even when compact myelin appears structurally intact, CNPase loss uncouples oligodendroglial metabolic and structural support from the axon, progressively impairing how action potentials travel and how synapses adapt^47,49^.

**Figure 8.**
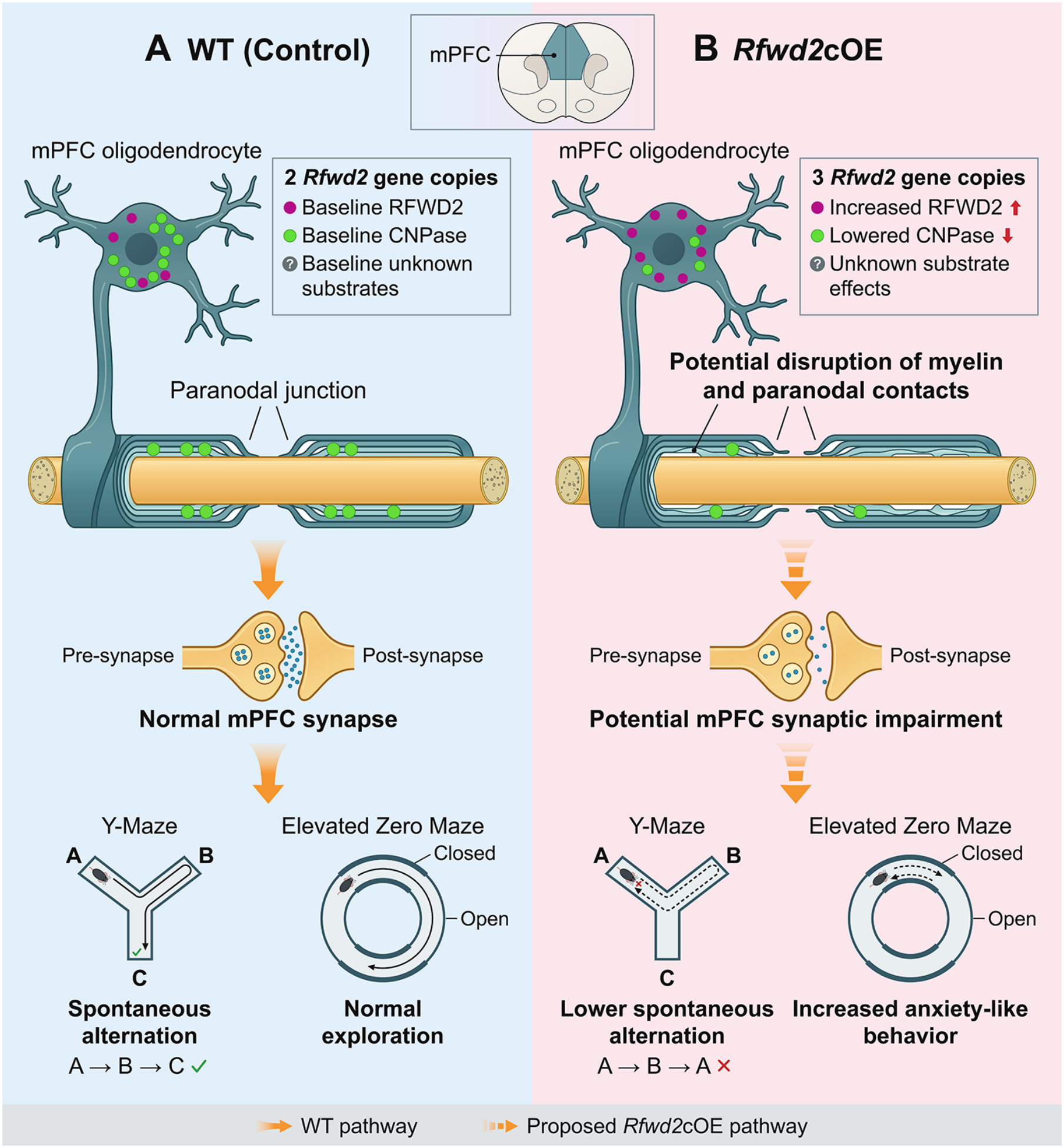
Working model. The consequence of Rfwd2 overexpression in oligodendrocytes on behaviors. Compared to wild-type (**Wt**) littermate controls (**A**), Rfwd2^cOE^ mice (**B**) had increased RFWD2 and decreased CNPase staining in the medial prefrontal cortex (mPFC). The Rfwd2^cOE^ mice displayed deficits in spatial working memory and increased anxiety-like behavior in the elevated zero maze and the Y-maze. CNPase is a potential substrate of RFWD2. Reduced CNPase and other unknown RFWD2 substrates may disrupt myelin and paranodal contacts, potentially impairing mPFC synaptic function and contributing to the observed behavioral abnormalities (dashed arrows).

RFWD2-mediated reduction of CNPase in the oligodendrocytes of these male *Rfwd2*^cOE+/−^ mice likely contributes to their behavioral phenotype: spatial working memory deficits and anxiety-like behaviors, consistent with reports that CNPase loss is linked to working memory impairments^45,78,79^, and aged heterozygous *Cnpase* knockout mice also display anxiety-like behaviors^52^. However, a conflicting report indicates homozygous *Cnpase* knockout exhibits reduced anxiety- and depressive-like behaviors (low emotionality) alongside greater stress resilience^80^. Determining whether restoring CNPase expression rescues the anxiety-like phenotype in *Rfwd2*^cOE+/−^ mice warrants future investigation.

Beyond CNPase, additional uncharacterized RFWD2 substrates in oligodendrocytes likely contribute to these phenotypes. Mapping the broader RFWD2 substrates in oligodendrocytes of the mouse brain using novel proteomic approaches will be essential to fully elucidate its physiological function^81^.

### The mechanisms underlying cognitive deficits and anxiety-like behaviors in oligodendrocyte-specific *Rfwd2*^cOE+/−^ mice

Based upon normal locomotion in the OFT, cognitive deficits in oligodendrocyte-specific *Rfwd2*^cOE+/−^ mice were not likely due to altered motor ability but were likely due to deficits in brain circuitry, as suggested by a positive correlation between poor cognitive performance and decreased spine density on mPFC pyramidal neurons in mice^32,82^. Decreased CNPase may indirectly alter neuronal synaptic function and circuit connectivity, though its primary pathology is progressive axonal degeneration rather than a direct, acute defect in dendritic spine formation^45,47,80^.

Although the spine density was not checked in mPFC pyramidal neurons of these *Rfwd2*^cOE+/−^ mice, the synaptic connections between mPFC pyramidal neurons and other brain areas^83,84^ are important for working memory and anxiety^82,85^. Dysregulation of the projections of mPFC pyramidal neurons causes cognitive deficits and anxiety-like behaviors^73^. In mouse models, oligodendrocyte dysfunction in the mPFC consistently drives synaptic dysfunction and bidirectional changes in dendritic spine density, depending on whether the pathology involves myelin loss or the loss of myelin-associated inhibitory proteins. Because oligodendrocytes and their precursors regulate axonal energy metabolism, synaptic pruning, and structural plasticity, disrupting them impairs mPFC network synchronization and leads to cognitive and behavioral deficits^70,77,86,87^.

Oligodendrocyte dysfunction in the medial prefrontal cortex (mPFC) may cause reduced dendritic spine density, impaired spine maturation, and disrupted synaptic plasticity^88,89^. Because oligodendrocytes regulate myelination, axonal metabolism, and trophic signaling in the mPFC, their impairment destabilizes the neuronal circuitry required to maintain healthy excitatory synapses^89,90^. Given the essential reol of oligodendrocyte function in working memory^41^, dysfunction of these cells may contribute to mPFC-dependent working memory deficits through neuronal connectivity destabilization and synaptic plasticity disruption.

Correlation has been reported between synaptic dysfunction and altered dendritic spine density in mouse mPFC with oligodendrocyte dysfunction^88,91^. The dendritic spine is highly dynamic, and spine density as well as morphology correlates with synaptic function^92^. There is a positive correlation between spine size and synaptic strength: a mushroom spine has better synaptic efficacy than a thin spine^93^. The head of the mushroom spine is stable, contains a high postsynaptic density and carries a high concentration of glutamate receptors, scaffolding molecules, and other proteins essential for postsynaptic function. Therefore, a further understanding of dendritic spine density and spine shape is key to elucidating the underlying mechanisms of oligodendrocyte-RFWD2 in cognition and anxiety. Determining whether oligodendrocyte RFWD2 alters dendritic spine plasticity in these oligodendrocyte-specific *Rfwd2*^cOE+/−^ mice is ongoing in our laboratory.

### The RFWD2-dependent ubiquitin-proteasome pathway contributes to behavioral phenotypes in Rfwd2^cOE+/−^ male mice

Proteolysis of specific substrates by the UPS regulates several important neural processes that are impaired in disorders associated with cognitive deficits and anxiety-like behaviors^94,95^. The UPS is also involved in both the pre- and postsynaptic compartments, regulating synaptic properties and dynamic postsynaptic changes on dendritic spines^94^. RFWD2-mediated behavioral changes may be regulated by the levels of its substrates, including CNPase via ubiquitination. Given the role of CNPase in cognition and anxiety, its reduced expression may contribute to the behavioral phenotypes observed in Rfwd2^cOE+/−^ male mice^96^. CNPase protein levels are significantly decreased in the oligodendrocytes of Rfwd2^cOE+/−^ male mice, presumably due to RFWD2-dependent increased protein ubiquitination and degradation.

In conclusion, Rfwd2^cOE+/−^ male mice exhibited spatial memory deficits and anxiety-like behaviors, which were accompanied by decreased levels of the CNPase substrate. Our findings reveal an important role for oligodendrocyte-RFWD2 in cognitive function and anxiety, and provide novel insights into how oligodendrocyte-RFWD2 may influence neuronal function and behavior through the regulation of CNPase and other substrate proteins

## Acknowledgments

We thank Dr. Yulan Xiong for his reading of the manuscript.

## Ethics Statement

All animal experimental procedures were approved by the Animal Care and Use Committee of UConn Health. The study was conducted in accordance with the ethical principles of animal use and care.

